# Screening development-altering candidate effectors from a plant-parasitic cyst nematode

**DOI:** 10.64898/2026.11.30.770189

**Authors:** Beth Molloy, Jie Zhou, Chongjing Xia, Priya Desikan, Paul Goodman, Olaf Prosper Kranse, Jemimah Abraham, Anika Damm, Adela Gaja Jeziersha-Suwińska, Mason Rugen-Hankey, Vincent C.T. Hanlon, Junior Lusu Kika, Unnati Sonawala, Victor Hugo Moura de Souza, Madalena Mendonça, George Harpum, Evan E. Ellison, Lida Derevnina, Sebastian Eves-van den Akker

## Abstract

Upon infection, plant-parasitic nematodes secrete a mixture of proteins termed effectors from two sets of pharyngeal gland cells into host root tissue. This triggers dramatic changes in host biology, including immune suppression and the formation of a specialised, plant-derived feeding site from which the nematode acquires nutrition. Despite the centrality of feeding-site formation to nematode parasitism, few effectors that mediate the underlying changes in host cell or developmental biology are known. Here we screened 74 gland-cell-expressed candidate effectors from the beet cyst nematode, *Heterodera schachtii*, for development-altering functions in the host plant *Arabidopsis thaliana*. Automated time-lapse imaging of effector overexpression lines revealed a large number of candidates with evidence of altered growth trajectories. These effects were almost exclusively inhibitory and predominantly specific to the roots. By contrast, only two candidates showed evidence of modulating immunity when screened in *Nicotiana benthamiana*. Clustering of eight growth parameters extracted from mean growth trajectories for each line resolved groups of effectors with distinct, often tissue specific, signatures, suggesting that diverse effectors can converge on a small number of growth outcomes. These results establish a phenotype-first route to screen and prioritise candidate effectors for further mechanistic characterisation, and substantially expand the known repertoire of candidate development-altering effectors in a major crop pest.

## Introduction

Parasitism is a successful and widespread life strategy, which poses a fundamental challenge: parasites must impose their own biological programme onto that of another organism. To survive, parasites must co-opt the regulatory networks controlling diverse aspects of host biology. At the molecular level, this is often attributed to the action of effectors - parasite-secreted proteins and other molecules that drive profound changes in host biology to benefit the parasite.

For plant parasites, effectors have mainly been characterised by their roles in activating and suppressing host immunity, and research into effector-triggered immunity (ETI) and effector-triggered susceptibility (ETS) has transformed our understanding of plant-parasite interactions [1,2]. Immunomodulation, however, is only one aspect of the parasitic programme. A growing body of evidence shows that many parasites also deploy effectors that directly reprogramme plant development [3]. This developmental manipulation underpins some of the most damaging plant diseases, because it allows parasites to convert host tissue into a specialised niche that can sustain them over prolonged periods [4]. Indeed, many parasites are named after their ability to alter host development.

A striking example of developmental manipulation by a plant parasite is that of the cyst nematodes, which induce the formation of a specialised feeding site, termed the syncytium, from host root tissue [5,6]. Upon infection, cyst nematodes invade the root and migrate towards the vascular cylinder, where they deliver a cocktail of effectors into a single initial cell through a specialised mouthpart called a stylet. This is concurrent with dramatic alterations in host cell biology, including cell cycle arrest, enlargement and proliferation of subcellular organelles and extensive remodelling of the cell wall. These changes result in the incorporation of hundreds of neighbouring cells into a single multinucleate nutrient sink that sustains the nematode for the remainder of its life cycle. The formation of the syncytium therefore exemplifies the coordinated reprogramming of cell and tissue identity by an invading parasite, and makes cyst nematodes a powerful system for dissecting how parasite effectors drive host developmental reprogramming.

Despite the central role of developmental manipulation in parasitism, our understanding of the effectors responsible remains fragmented, with only a handful of development-altering effectors identified to date (reviewed in Molloy et al. 2023 [7]). This is largely due to two limitations. First, pathogen effector genes are difficult to identify in general, because intense diversifying selection drives rapid divergence in sequence and function [8]. Second, unlike immunomodulatory effectors, there is a lack of medium-to-high-throughput methods for screening candidate effectors for development-altering activity. Effector discovery has therefore relied mainly on the characterisation of individual candidates, usually selected for their similarity to known virulence factors or host plant components, such as the CLE-peptides, which mimic host peptide hormones and engage plant receptor-like kinases (RLKs) to promote syncytium formation [9].

Whilst these studies have been essential for establishing that nematode effectors can manipulate plant developmental signalling, the approach is limited in scope. Homology-based searches cannot detect the large proportion of effectors that bear no resemblance to proteins with known functions, and functional characterisation has typically been restricted to one or two candidates per study. Overcoming these limitations requires two advances: first, a comprehensive and unbiased definition of the effector repertoire of a cyst nematode; and second, a scalable functional assay that can identify developmental phenotypes across a large panel of candidates, without prior knowledge of their molecular targets [7]. In recent work, we addressed the first of these advances by defining the effector repertoire of the beet cyst nematode *Heterodera schachtii* using transcriptomics targeted to the nematode’s effector-producing gland cells [10]. This identified hundreds of novel candidate effector genes, and revealed a concerted strategy of effector deployment across the parasitic life cycle, providing the foundation for large-scale functional screening of novel candidates.

Here, we leverage this resource to identify candidate effectors with potential roles in the development-altering component of parasitism. In doing so we address the second major limitation by individually expressing 70 novel candidate effectors, and four genes from previously described effectors families, individually in the host plant *Arabidopsis thaliana* and using automated time-lapse imaging to track shoot and root growth trajectories. This phenotype-first approach requires no prior knowledge of effector function and instead uses overexpression phenotypes to prioritise candidates for downstream investigation. This screen identified a large number of candidate effectors with some evidence of altered growth trajectories when overexpressed *in planta*. Clustering of growth parameters revealed that highly divergent effectors often produced similar trajectories, suggesting that effectors with distinct modes of action may converge on shared plant processes. A minority of candidates (two) also showed potential immunomodulatory activity when screened in *N. benthamiana*.

These findings substantially expand the known landscape of development-altering effectors in a major agricultural pest and provide the foundation for further molecular characterisation of the most promising candidates. More broadly, they establish a new experimental route for identifying molecular determinants of developmental manipulation by parasites. Identifying the host targets of promising effector candidates from this screen could reveal new opportunities for engineering nematode resistance, provide tools for biotechnology and shed light on the core host processes that underpin parasitic success.

## Results and Discussion

### Candidate effector selection

In previous work, we defined a putative effector repertoire of *H. schachtii* using transcriptomics targeted to nematode effector-producing gland cells [10,11]. Here, we selected gland-cell-expressed candidate effectors from this repertoire for screening for development-altering activity based on the criteria outlined below (Table S1). Previous studies of changes in subcellular architecture [5], expression of auxin reporters [12] and transcriptional programmes [11] in response to *H. schachtii*, place the beginning of syncytium formation before 48 hours post infection (hpi), such that nematodes are sedentary and the feeding site is already being established by this timepoint. Furthermore, transcriptional networks of correlated gene expression between effectors and *A. thaliana* genes over the course of infection revealed an enrichment of immunity-related plant genes at the infective life stages and not the biotrophic life stages [10]. Together, these findings led us to predict that development-altering effectors may be enriched amongst those with a peak of expression broadly centred on 48 hpi.

We combined this criterion with a second, independent axis of selection based on evolutionary distribution. Effectors lacking recognisable orthologs may reflect species-specific adaptations and novel functions, whereas those with orthologs restricted to the cyst nematodes may mediate core parasitic mechanisms conserved across the clade. We therefore prioritised both classes: i) *H. schachtii* candidate effectors with no sequence or structural similarity to any gene from any other nematode species (as defined by precalculated OrthoMCL analysis [13] and structure-based similarity search, Foldseek [10]); and ii) effectors with sequence similarity restricted to the cyst nematode clade (genera *Heterodera* and *Globodera*), which induce syncytial feeding sites. These combined criteria yielded 74 effectors, which were synthesised without their signal peptides (SignalP 6.0) for subsequent functional screens (Fig. 1A).

The selected candidate effectors were largely uncharacterised — with 86% lacking any informative functional domain annotations (InterProScan) — and represented 65 distinct effector families. For comparison, and to act as positive controls, we included four effectors from known cyst nematode effector families within the 74 selected. These were three effectors with homology to the GLAND4-32e03-1106-3e10-6e07-10a07 effector family [11,14–16], hereafter referred to as GLAND4 family effectors. Previously characterised members of the of 26 member GLAND4 family (as defined by Molloy et al. 2024 [10]) have been reported to interact with host transcriptional machinery, albeit through seemingly distinct mechanisms. Although no phenotypic differences were reported when the effector originally named GLAND4 was overexpressed in *A. thaliana* [14], a strong growth inhibition phenotype was reported in the shoot and the root for the effectors originally named 32e03 [15] and 10a07 [16]. We also included one 19C07 effector, which has been shown to interact with the Arabidopsis auxin influx transporter LAX3, with an overexpression phenotype characterised by rapid lateral root emergence [17].

Almost half (45%) of selected candidates peaked in expression at the 10-48 hpi or 48 hpi life stages (as defined in Siddique et al. 2022 [11]). Of the selected effectors, 16% were *H. schachtii*-specific, 31% were restricted to *Heterodera* and 48% were shared across the cyst nematodes, compared to the full effector repertoire in which 6% of effectors are specific to *H. schachtii*, 20% are restricted to *Heterodera* and 15% are shared across the cyst nematodes. The predicted sub-cellular localisation of selected effectors (based on DeepLoc 2.1 prediction of the mature effector without signal peptide) was 38% nucleo-cytoplasmic, 23% apoplastic, 16% nuclear, 8% cytoplasmic and 5% nuclear-apoplastic (Fig. 1B). These 74 selected candidates were synthesised and transformed into *Agrobacterium tumefaciens* for downstream screening for immunity- and development-altering functions by transient expression in *Nicotiana benthamiana* and stable expression in *A. thaliana*, respectively.

**Figure 1.**
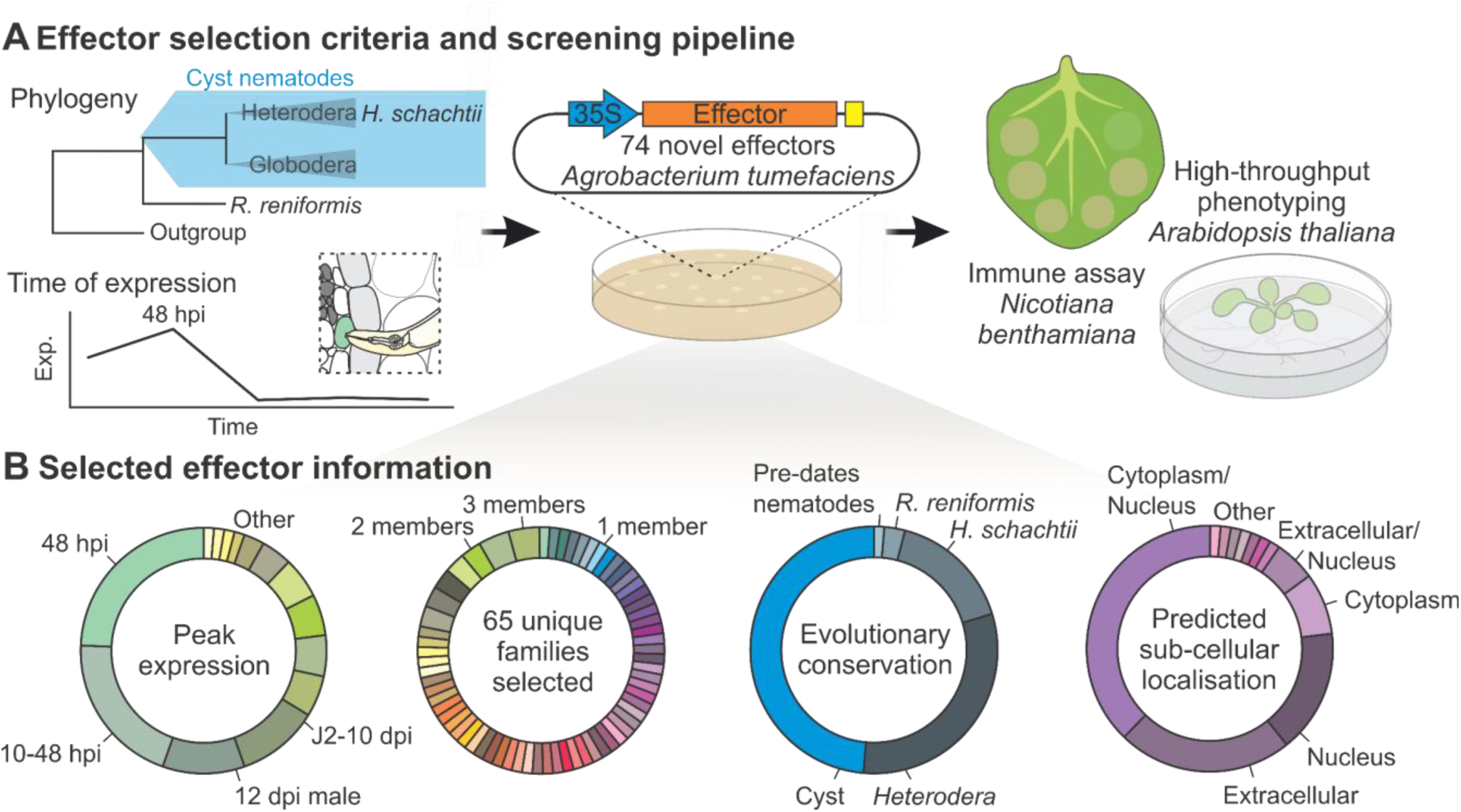
Selection and screening pipeline for candidate development-altering effectors. **A.** Graphic showing the selection and screening of 74 gland-cell-expressed candidate effectors using a combination of phylogenetic (*H. schachtii* specific or cyst-nematode-restricted) and life-stage transcriptomic (biotrophic life stages) information. These candidates were subsequently transformed into *A. tumefaciens* for downstream screens for immunity- and development-altering functions by transient expression in *N. benthamiana* and stable expression in *A. thaliana*, respectively. **B.** Doughnut charts summarising the composition of selected effectors in terms of: when each effector gene peaks in expression across the nematode life cycle; effector family membership; when effector gene sequences evolved; predicted sub-cellular localisation (DeepLoc 2.1; Table S1).

### A minority of candidate effectors show immunomodulatory functions when screened in *N. benthamiana*

To determine the efficacy of our selection pipeline in excluding immunomodulatory functions and to potentially rule out as many developmental phenotypes resulting from immune activation as reasonably possible, we first screened all 74 candidates using existing high-throughput assays for immunomodulatory activity.

Candidate effectors were tested for their ability to activate or suppress the hypersensitive immune response (HR) in wild-type *N. benthamiana*. To test for HR activation, individual effectors were transiently expressed in *N. benthamiana* leaves by *Agrobacterium* infiltration. Leaves were then scored for cell death, which can indicate HR activation, using a modified version of the HR scoring system previously used by Derevnina et al. [18]. Empty vector was included as a negative control, and a secreted RxLR effector from *Phytophthora infestans*, PITG_12791, was included as a positive control as it activated HR in *N. benthamiana*.

Of the 74 candidate effectors, only Hsc_gene_10004 caused statistically significant cell death (bestHR bootstrap test [19]; Fig. 2i, Table S3). This could suggest either direct recognition by a host receptor or perturbation of an essential host process guarded by the plant immune system, although further experimental characterisation is needed to rule out non-specific cell death as a result of effector overexpression.

Hsc_gene_10004 is conserved across cyst nematodes, peaks in expression at 48 hpi, and is enriched in nematode gland cell libraries from biotrophic life stages, pointing to a role in parasitic establishment. Hsc_gene_10004 is predicted to encode a 251-amino-acid secreted protein (SignalP 6.0) that, once the signal peptide is cleaved, forms a peripheral membrane-associated mature protein (DeepLoc 2.1). AlphaFold 3 models of mature proteins generated in the presence of oleic acid had higher mean confidence scores (mean pLDDT = 78.7 ± 2.5, mean pTM = 0.274 ± 0.012, n = 25) than those generated without (mean pLDDT = 65.1 ± 1.2, mean pTM = 0.223 ± 0.008, n = 25) consistent with lipid association. The acidic C-terminal region is predicted to be solvent-exposed, suggesting a role in protein-protein interactions at the host cell membrane.

In parallel, to test for HR suppression, effectors were transiently co-expressed with AvrPto/Pto, with a loss of AvrPto/Pto-mediated cell death indicating suppression. AvrPto from *Pseudomonas syringae* pv. *tomato* binds the tomato serine/threonine kinase Pto, which activates Prf, a protein essential for AvrPto/Pto-mediated HR [20]. An empty vector and the known suppressor SPRYSEC15 (SS15) from the potato cyst nematode *Globodera rostochiensis* [18] were used as negative and positive controls, respectively (Table S4). Only one effector, Hsc_gene_17002, significantly suppressed AvrPto/Pto-mediated cell death (bestHR bootstrap test [19]; Fig. 2ii, Table S5).

Like Hsc_gene_10004, Hsc_gene_17002 peaks in expression at 48 hpi and is enriched in gland cell libraries at the biotrophic life stages. However, unlike Hsc_gene_10004, it is restricted to the genus *Heterodera*. Hsc_gene_17002 is predicted to encode a 294-amino-acid secreted protein (SignalP 6.0) that, once cleaved, forms a nucleo-cytoplasmic mature effector (DeepLoc 2.1) containing a nuclear localisation signal and a C-terminal ubiquitin-like domain. The ubiquitin-like domain (residues 137-247 of the mature protein) was confidently predicted (domain pLDDT = 88.5 ± 0.4, n = 25; AlphaFold 3) despite low overall confidence (mean pLDDT = 60.6 ± 0.5, n =25; AlphaFold 3), likely indicating a genuine structural feature. This could suggest that Hsc_gene_17002 engages or perturbs the proteasome or ubiquitin-pathway components to suppress host immune responses to nematodes.

Overall, only two of the 74 candidate effectors showed evidence of immunomodulatory activity in these screens. These assays report cell death in a non-host species and test a single elicitor combination (AvrPto/Pto) for suppression, so this likely represent a lower bound of immunomodulatory activity within the candidate effectors. Even so, the low hit rate supports our selection of candidates involved in manipulating development, and is consistent with previous findings that implicate host immune activity in the infective, rather than the biotrophic, stages of nematode parasitism [10].

**Figure 2.**
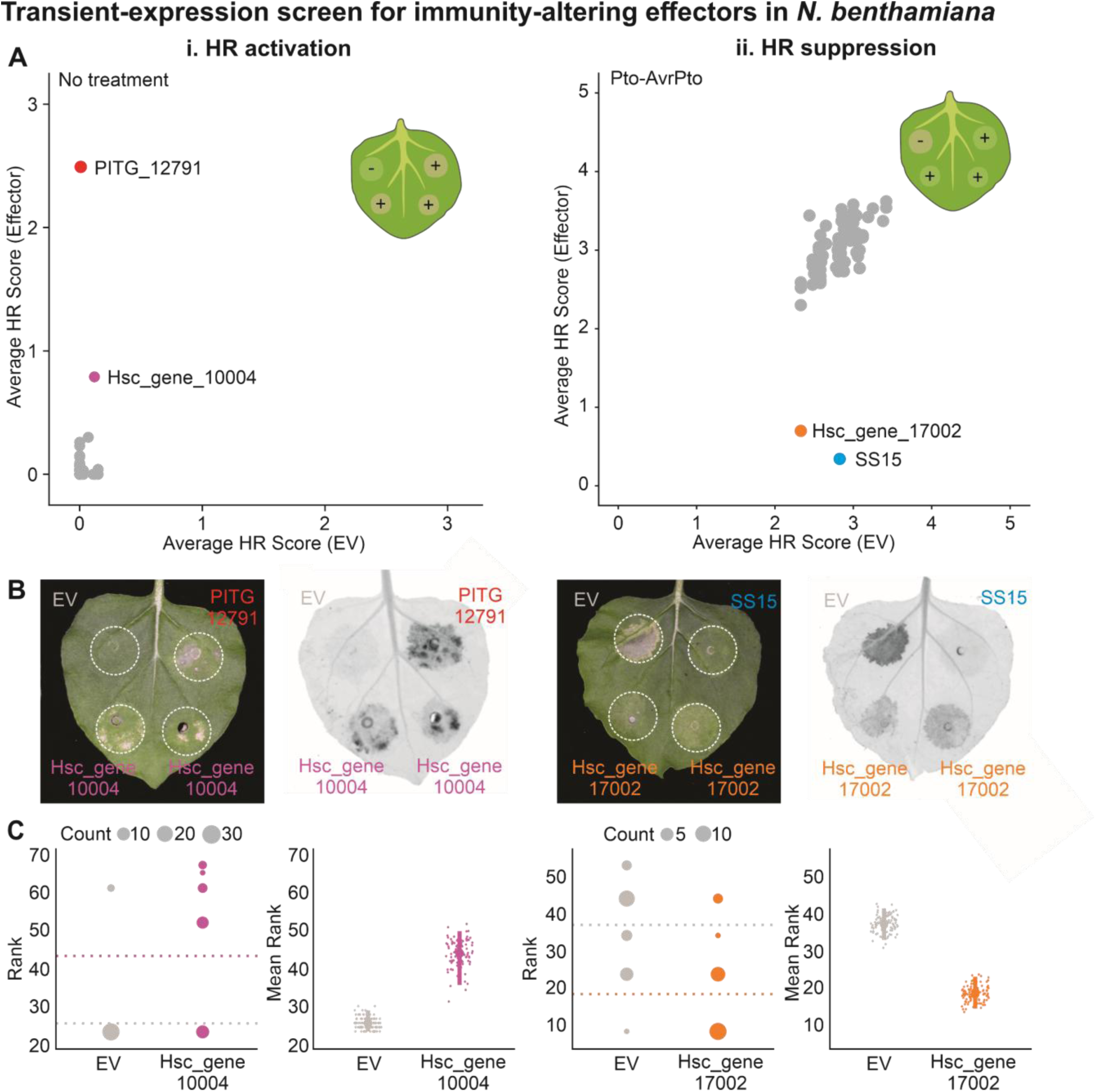
Agrobacterium-mediated transient expression screen for immunity-altering effector functions in *N. benthamiana*. **A.** Scatter plot showing the average HR score upon *N. benthamiana* leaf infiltration with *A. tumefaciens* containing each candidate effector (n = 74) versus the average HR score for the corresponding empty vector controls (same leaf) for both HR activation (i) and HR suppression (ii). To screen for HR suppression, individual effectors were co-infiltrated with AvrPto and Pto, which together elicit HR. Aggregated HR scores for all replicates are shown for positive controls for each screen. These were: i) HR activator PITG_12791 from *Phytopthora infestans* (red); and ii) AvrPto/Pto-mediated HR suppressor SPRYSEC15 (SS15) from *Globodera rostochiensis* (blue). Average scores are based on three independent experiments, each with nine infiltrated leaves (three leaves per plant, on three plants). One effector, Hsc_gene_10004, significantly activated HR (i) and one effector, Hsc_gene_17002, significantly suppressed AvrPto/Pto-mediated HR (ii). **B.** Representative *N. benthamiana* leaves 5 days after infiltration with immunomodulatory effectors and controls. Leaves were imaged using both visible and UV light. For HR activation (i), the empty vector, PITG_12791 control and Hsc_gene_10004 are labelled on the leaf. For HR suppression (ii), the empty vector, SS15 control and Hsc_gene_17002 are labelled. **C**. Bootstrap resampling tests for HR scores from i) Hsc_gene_10004 and ii) Hsc_gene_17002 (bestHR R package [19]), with a lower significance cut-off of 0.025 and an upper significance cut-off of 0.975. Test samples with mean ranks falling outside of the control’s bootstrap distribution cut-offs were considered significantly different from the control.

### Screening in *A. thaliana* reveals static and dynamic effector phenotypes

To identify potential effectors that alter plant development, we screened all 74 *H. schachtii* candidates for their ability to alter growth when constitutively expressed in the host plant *A. thaliana* (Col-0) under the control of the cauliflower mosaic virus (CaMV) 35S promoter. For each construct, we screened approximately 10 independent first-generation transformants (T1), each representing a separate transformation event. Independent insertions capture a range of expression levels and transgene positions for each construct, meaning a phenotype shared by multiple plants transformed with the same construct is unlikely to be a positional artefact. Effector overexpression lines, as well as wild-type, empty vector and GFP controls, were imaged from above and below between 6 and 34 days post-stratification with a custom imaging platform [21], and images were analysed using automated image recognition and phenotype-extraction tools [22,23]. Individual plants were also visually inspected and manually scored, allowing complementary quantitative and qualitative approaches to phenotyping.

For the qualitative approach, over the imaging period, plants in 39 of the 74 effector overexpression lines showed some obvious visible growth or developmental abnormalities when inspected, including absent or reduced germination, early seedling lethality, dysregulated growth, and mild or severe growth arrest. These occurred at frequencies ranging from 8-88% of T1 plants per line (Table S6; examples in Fig. 3A). No comparable abnormalities were observed in any of the control plants, suggesting that these phenotypes are the result of effector expression rather than the transformation process or T-DNA insertion.

For the quantitative approach, shoot and root growth trajectories were extracted from the resulting images using an automated image-analysis pipeline, incorporating a recently developed root-segmentation method, Root-TransUNet [22] (Fig. 3B). The data were then cleaned before the extraction of growth parameters, ultimately removing two lines — Hsc_gene_15285 and Hsc_gene_25287 — due to few valid timepoints and no growth, respectively. Although the lack of growth of Hsc_gene_25287 may reflect effector activity, and it therefore remains a candidate of interest, it could not be included in quantitative analysis of growth dynamics. From the growth trajectories of remaining replicates for the remaining 72 overexpression lines and three controls, we derived eight parameters for each of roots and shoots, capturing static and dynamic growth: final area; area under the growth curve (AUC); mean and maximum absolute growth rate (AGR); mean, maximum and final relative growth rate (RGR); and time to 10 mm^2^ (Fig. 3C; shoot, Table S7; root, Table S8). This enabled quantitative comparison of above- and below-ground phenotypes across all lines.

Quantification of final area at 34 days post-stratification showed that nine effector lines differed significantly from pooled controls in shoot area, and 30 in root area, in every case showing reduced overall growth (Mann-Whitney *U* test against pooled controls, Benjamini-Hochberg FDR < 0.05; Table S9). Two lines – Hsc_gene_4445 and Hsc_gene_18724 – had fewer than three surviving replicates and therefore were not statistically tested. Mean final shoot area per line ranged from 13.4 mm^2^ to 215.6 mm^2^ compared to a control mean of 158.9 mm^2^, and mean final root area ranged from 29.3 mm^2^ to 155.5 mm^2^ (control mean 132.0 mm^2^). The strongest shoot effect was seen for Hsc_gene_7904 (a GLAND4 family effector), which reduced mean shoot area by 145.4 mm^2^, and the strongest root effect was seen for Hsc_gene_17932, which reduced mean root area by 102.8 mm^2^.

Correlation analysis between all eight growth parameters showed that only AUC, mean absolute growth rate and maximum absolute growth rate were strongly positively correlated with final area (Spearman’s rank correlation coefficient, ρ ≥ 0.94 in shoot and root tissue; Fig. 3D; Fig. S1), and time to 10 mm^2^ was strongly negatively correlated with final area (ρ = −0.81 shoot, ρ = −0.72 root). In contrast, final area was only weakly correlated with mean (ρ = 0.27 shoot, ρ = 0.52 root), maximum (ρ = −0.28 shoot, ρ = 0.15 root) and final relative growth rate (ρ = −0.03 shoot, ρ = 0.03 root) indicating that relative growth rates capture aspects of growth not reflected in final area.

Because a number of growth parameters capture dynamics distinct from final area, we examined how they varied across lines. For mean relative growth rate, no lines were significantly different from pooled controls in the shoot, whereas 32 lines differed significantly (all reduced) in the root (Mann-Whitney *U*, Benjamini-Hochberg FDR < 0.05; Table S9), with the strongest reductions seen for Hsc_gene_17932 and Hsc_gene_8449 (a GLAND4 family effector). Maximum relative growth rate did not differ significantly for any line in either tissue, and final relative growth rate showed a significant increase in the shoot of one line (Hsc_gene_19959) and a significant decrease in the roots of two lines (Hsc_gene_7904 and Hsc_gene_8449).

Taken together, these results show that effector overexpression is biased towards growth inhibition across most parameters. Mild growth inhibition may be a result of basal immune activation or cytotoxicity of high concentrations of ectopically expressed proteins, and disentangling this from direct changes mediated by effectors would require further experiments. However, statistically significant effects were almost exclusively inhibitory, with only a single line showing a significant change in a parameter indicating increased growth (Hsc_gene_19959, which showed increased final relative growth rate). Root tissue was generally more sensitive than shoot tissue, showing more frequent and larger reductions across parameters, in line with the fact that roots are the primary tissue infected by cyst nematodes. As previously reported, the GLAND4 family effectors Hsc_gene_7904 and Hsc_gene_8449 produced severe growth inhibition across multiple parameters [15,16]. A large number of novel effectors – most notably Hsc_gene_17932 – were also implicated in significant changes to multiple growth parameters, highlighting these effectors as priority candidates for further molecular characterisation.

**Figure 3.**
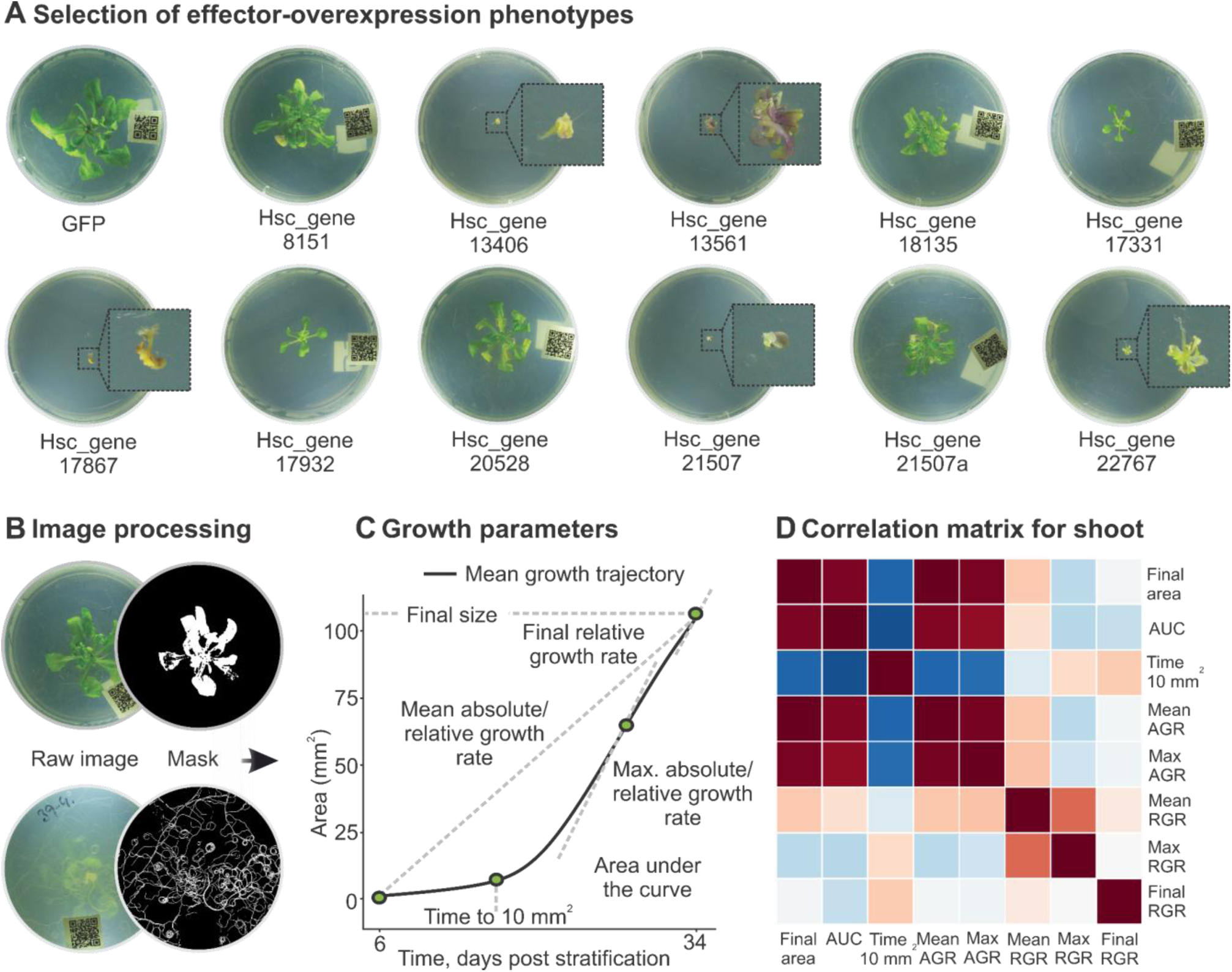
Automated imaging and image-analysis pipeline for extracting static and dynamic growth parameters from effector-overexpressing lines. **A.** Images of the most pronounced effector overexpression phenotypes in *A. thaliana* at 34 days post-stratification compared to a GFP control (summarised in Table S6). Both effectors and GFP were constitutively expressed under the control of the CaMV 35S promoter. **B.** Downstream image-processing pipeline in which raw images of the shoot and root for each plant, taken between 6 and 34 days post-stratification, were segmented to give binary masks using custom Python scripts for the shoot [21] and Root-TransUNet for the root [22]. Projected area was calculated from masks at each timepoint for each T1 plant, and replicates were aggregated to produce mean growth trajectories for each line **C.** Example mean growth trajectory for an arbitrary line with extracted parameters: final area; area under the growth curve (AUC); mean and maximum absolute growth rate (AGR); mean, maximum and final relative growth rate (RGR); and time to 10 mm^2^. **D.** Correlation matrix showing Spearman’s rank correlation coefficients between all eight growth parameters in the shoot across all effector overexpression lines and controls, where red denotes a positive correlation, blue a negative correlation, and colour intensity denotes strength of correlation between two parameters (for ρ values and corresponding root matrix see Fig. S1).

### Integrated root and shoot phenotyping reveals distinct clusters of effector activity

After examining each growth parameter separately for above- and below-ground tissues, we combined all parameters to obtain a global view of effector-induced growth patterns across the screen. All eight parameters from both shoot and root tissues were analysed by two complementary approaches: hierarchical clustering (Euclidean-distance Ward’s hierarchy on Z-scored parameter values), which assigns each line to a cluster, and nonlinear dimensionality reduction (UMAP), which projects the same data into two dimensions for visualisation. The more granular analysis, hierarchical clustering, grouped the 72 effector overexpression lines with extractable growth data, and the three controls, into 12 clusters with distinct growth signatures.

Two clusters defined baseline growth: Cluster 10 (n = 16), which contained the empty vector and GFP controls; and Cluster 11 (n = 6), which contained the wild-type control. Relative to Cluster 11, Cluster 10 showed a slight reduction in overall size and absolute growth, possibly reflecting a minor growth penalty associated with transformation and/or T-DNA insertion.

Against this baseline, two clusters captured the strongest inhibition. Cluster 1 (n = 1) comprised a single line – Hsc_gene_17932 – with very low final area, AUC, absolute growth rate (mean and maximum) in both tissues, very low mean relative growth rate in the root and very high time to 10 mm^2^. Cluster 2 (n = 2) contained the GLAND4 family effectors Hsc_gene_7904 and Hsc_gene_8449. Its signature was similar to that of Cluster 1, and was distinguishable from Cluster 1 by lower relative growth rate in both the shoot and root. This is consistent with the severe overexpression phenotypes previously reported for the GLAND4 family members 32E03 and 10A07, which act through distinct mechanisms despite similar phenotypes. 32E03 inhibits host histone deacetylases and derepresses rRNA genes during feeding-site formation, with high levels of ectopic 32E03 leading to compensatory silencing via DNA methylation and growth inhibition [15]. 10A07, by contrast, binds the IAA16 transcriptional repressor to perturb auxin signalling in the feeding site, and inhibits growth when expressed constitutively and ectopically [16]. The fact that effectors produce comparable growth trajectories when overexpressed in whole plants via seemingly unrelated routes suggests that other strongly inhibitory effectors such as Hsc_gene_17932 may likewise target core growth-regulatory processes during parasitism.

Cluster 3 (n = 3) and Cluster 4 (n = 6) showed progressively more moderate growth reductions in both tissues. Cluster 4 contained Hsc_gene_10004, which induced cell death in *N. benthamiana*, indicating that this reduced growth could reflect a cell-death response in some plants rather than a genuine developmental perturbation. Notably, the other members in Cluster 4 did not induce a cell death response in *N. benthamiana* so may result in comparable developmental phenotype through other means.

Interestingly, several clusters showed differential effects between the shoot and root. Cluster 5 (n = 15) resembled control Cluster 10 in the shoot but showed weakly reduced final root area and absolute growth rate, and also contained the third GLAND4 family effector, Hsc_gene_9841. This contrast between individual members of the GLAND4 family mirrors the literature, where *A. thaliana* plants overexpressing the effector initially called GLAND4 (after which the family is named) is phenotypically indistinguishable from wild type, despite repression of defence-related genes and increased susceptibility to pathogens [14]. Cluster 6 (n = 6) showed the inverse of Cluster 5, with comparably weak root inhibition, but more pronounced – although still modest – inhibition of the shoot. Cluster 7 (n = 11) combined weak shoot inhibition with moderate root inhibition and contained Hsc_gene_17002, which suppressed AvrPto/Pto-mediated cell death in *N. benthamiana*.

Cluster 8 (n = 3) showed high mean, maximum and final relative growth rates in shoot and root, despite final area and absolute growth rate remaining similar to, or slightly below control levels. This cluster contained the 19C07 effector Hsc_gene_6481. 19C07 is known to interact with the auxin influx transporter LAX3 [17], and the Cluster 8 trajectory is consistent with its reported overexpression phenotype of rapid lateral root emergence. However, confirming this at the phenotypic level would require direct quantification of lateral root number and emergence rate, which in turn requires the development of segmentation tools capable of differentiating between primary and lateral roots. The accompanying rapid shoot growth observed in this screen may also indicate auxin-mediated rapid growth in above-ground tissues.

Cluster 9 (n = 4) showed a similar pattern to Cluster 8, but with effects largely restricted to the roots. Because the feeding-site transcriptional programme includes genes normally expressed in the shoot and well as genes normally expressed in the root [11], such tissue-specific effects in a number of clusters may reflect the tissue-specific expression of effector targets in uninfected plants.

Cluster 12 (n = 2), containing Hsc_gene_5347 and Hsc_gene_6564, seem to be characterised by increased final area and absolute growth rate, although neither of these increases were found to be statistically significant when tested individually (Mann-Whitney *U* test against pooled controls, Benjamini-Hochberg FDR > 0.05). Although a greater number of replicates will be required to conform this trend, Cluster 12 was the only cluster that suggested any overall growth promotion. Given that effector overexpression was otherwise predominantly growth-inhibitory, these two effectors could still be of particular interest for further functional characterisation.

Taken together, this integrated analysis identifies 53 effector overexpressing lines that fall into phenotypic clusters other than those containing negative controls, and establishes a phenotype-first route to effector characterisation that requires no prior knowledge of molecular function. Clustering of growth parameters across lines provides greater resolution compared to per-parameter analysis and end-point measurements alone, as it reveals distinct, tissue-specific phenotypic signatures whilst still recovering the controls and the most strongly affected lines. Further to this, where a cluster contains an effector from a family where mechanisms of action are known, it offers a basis for generating hypotheses about co-clustering effectors.

Several limitations constrain the interpretation of these results. Most fundamentally, constitutive expression throughout the plant is far removed from the localised, transient delivery of effectors into a small set of root cells during parasitism, and lacks the infection context in which effectors normally act – both in terms of additional effectors delivered at the same timepoint [10] and the transcriptional state of the host during parasitism [11]. Phenotypes should therefore be regarded as evidence that an effector can engage plant processes, rather than of a specific role in parasitism. The predominance of growth inhibition across the screen also warrants caution, as milder reductions may reflect the metabolic and proteotoxic burden of high levels of expression rather than specific effector activity.

Despite these limitations, this screen substantially expands the set of candidate development-altering effectors available for characterisation in a major crop pest. The data in this study provide a resource for prioritisation of candidate effectors based on magnitude of phenotype, co-clustering and tissues specificity, or by the intersection of these criteria with existing gland-cell, life-stage or evolutionary data (Table S1) [10,11]. The strongest candidates, most notably Hsc_gene_17932, now warrant molecular characterisation in the context of infection. Ultimately, defining the host processes that cyst nematodes co-opt to build a feeding site will reveal both the mechanisms of developmental manipulation by a plant parasite as well as new targets for engineering durable nematode resistance.

**Figure 4.**
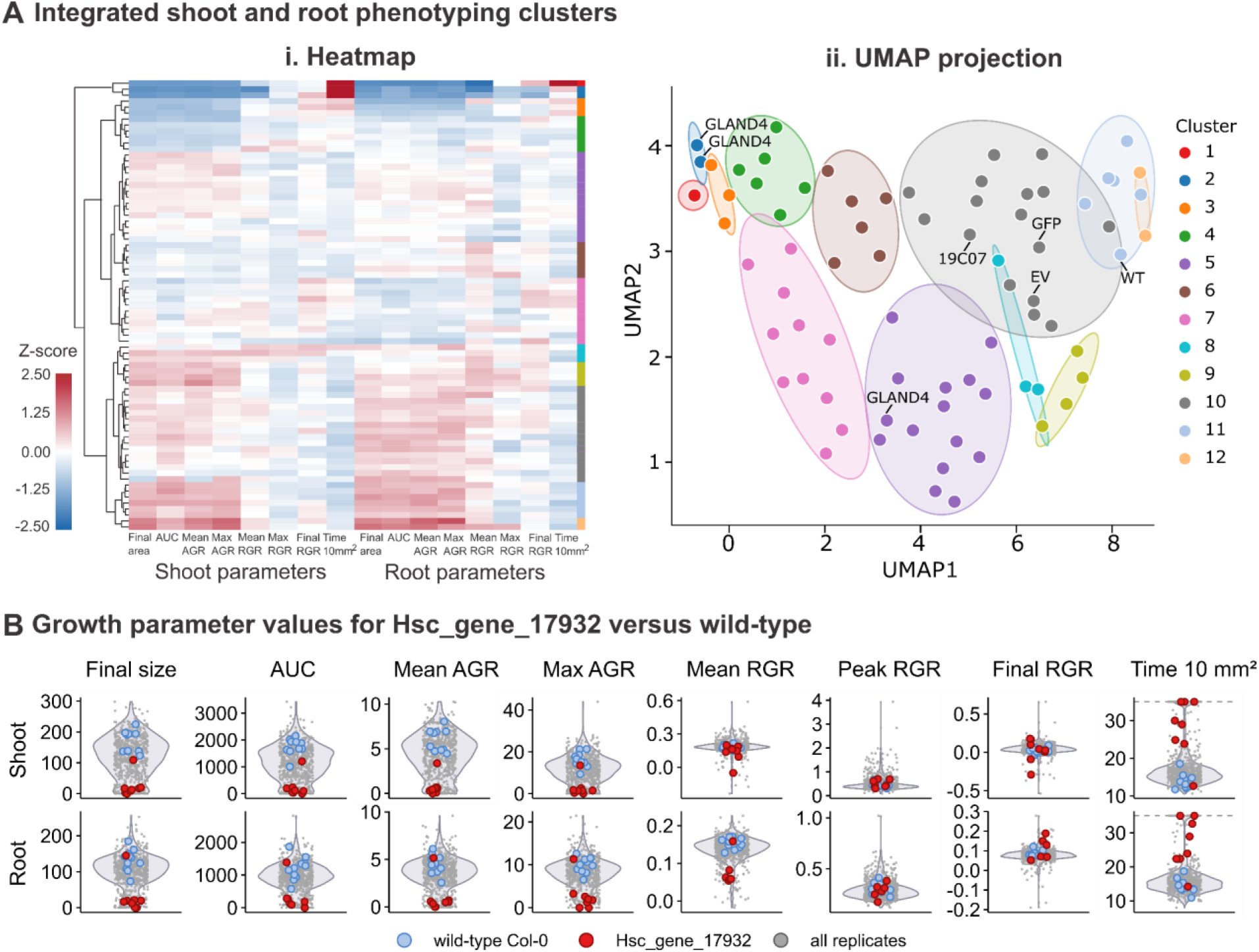
Combined phenotypic clustering of *A. thaliana* lines overexpressing *H. schachtii* candidate effectors and controls. **A.** Hierarchical clustering (i, Euclidean-distance, Ward’s hierarchy on Z-scored parameter values; see Materials and Methods), and nonlinear dimensionality reduction (ii, UMAP)), for all average growth parameters (final area; area under the growth curve (AUC); mean and maximum absolute growth rate (AGR); mean, maximum and final relative growth rate (RGR); and time to 10 mm^2^) for both the shoot and root tissues of effector overexpression lines and controls (wild-type Col-0, empty vector and GFP) visualised as: i) a heatmap with associated dendrogram; and ii) a UMAP projection showing UMAP1 vs UMAP2 **B.** Violin plots showing a comparison between individual T1 plants overexpressing Hsc_gene_17932 (Cluster 1, n = 1; red dots) and the wild-type Col-0 control (Cluster 11, n = 6, blue dots) for growth parameters for shoot and root tissues, against a background of all individual T1 repeats for all effector overexpression lines and controls (grey dots).

## Materials and Methods

### Generation of *A. tumefaciens* strains

*Heterodera schachtii* effector sequences, with predicted signal peptides removed (SignalP 6.0) were codon optimised for *N. benthamiana*, domesticated for Golden Gate cloning and synthesised by GeneArt (Thermo Fisher Scientific, Waltham, MA, USA) as Golden Gate Level 0 modules with BsaI restriction sites added at both ends (Table S1). Expression constructs were generated by Golden Gate assembly of each effector, or GFP for the control construct, into the binary vector pEE042924. pEE042924 was assembled using modules derived from pTRANS_210d, pMOD_A44800EC, pMOD_B4800EC, pMOD_C0000 [24] to encode a hygromycin resistance cassette, an oleosin-RFP fusion (OLE1-RFP) for fluorescent seed selection [25], and BsaI restriction enzyme target sites. In all constructs, the coding sequence was placed under the control of the cauliflower mosaic virus (CaMV) 2x35S promoter (pICH51288 - addgene #50269) and 35S terminator (pICH41414 addgene #50337).

Assembled constructs were transformed into *Escherichia coli* strain DH5α, extracted and verified by nanopore sequencing (Source BioScience, Cambridge, UK). Verified constructs were then introduced into *A. tumefaciens* strain GV3101::pSOUP by electroporation and selected on plates containing kanamycin, gentamycin and rifampicin. A strain transformed with empty vector pEE042924 was generated as a negative control for both screens.

### Cell death and suppression assays in *N. benthamiana*

In addition to the *A. tumefaciens* transformed with effector and empty vector constructs, GV3101::pSOUP was transformed with pre-existing constructs encoding the following: the HR activator PITG_12791, a secreted RxLR effector from *Phytophthora infestans* (pICSL86977 backbone, TSL SynBio, with CaMV 35S promoter and OCS terminator [26]); AvrPto, an effector from *Pseudomonas syringea* pv. *tomato* (pTFS40 backbone [27], with 35S promoter, C-terminal Flag and OSC terminator); the tomato serine/threonine kinase Pto from *Solanum lycopersicum* (pTFS40 backbone, with 35S promoter, C-terminal GFP, OCS terminator) [28]; and the AvrPto/Pto-mediated HR suppressing effector SPRYSEC15 (SS15) from the potato cyst nematode *Globodera rostochiensis*. To generate the suppression construct, SS15, with signal peptide removed (SignalP 6.0), was codon optimised for *N. benthamiana*, domesticated for Golden Gate cloning and synthesised by GeneArt (Thermo Fisher Scientific, Waltham, MA, USA) with BsaI restriction sites added at both ends and assembled into pJK001c-mRFP [29] with 2x35S promoter (pICH51288 - addgene #50269) and 35S terminator (pICH41414 addgene #50337).

Candidate effectors were tested for their ability to activate or suppress the hypersensitive response (HR) in wild-type *N. benthamiana* by transient expression following agroinfiltration. Plants were grown at 22°C under 16 h light/8 h dark photoperiod, 160 µMol light intensity, and 55 % humidity, and the three youngest fully expanded leaves of 4- to 5-week-old plants were infiltrated. *Agrobacterium tumefaciens* GV3101::pSOUP strains carrying each individual construct described above were pelleted from 400 mL liquid cultures and resuspended in infiltration buffer (10 mM MES, 10 mM MgCl_2_, pH 5.6, with 150 µM acetosyringone). Suspensions were adjusted to a final OD_600_ of 0.5 for the *H. schachtii* effectors, SPRYSEC15 and the empty vector control, and 0.2 for AvrPto and Pto.

To assay HR activation, each effector was infiltrated alone, alongside PITG_12791 as a positive control for activation. To assay HR suppression, each effector was co-infiltrated with AvrPto and Pto, which together elicit HR, alongside SPRYSEC15 as a positive control for suppression. In both assays, every leaf was infiltrated with the test constructs alongside an empty vector control and a positive control, allowing paired comparison within the same leaf. Leaves were imaged 5 days after agroinfiltration with a Canon DS126741 DSLR camera (Canon Inc., Tokyo, Japan) under visible light, and with an Amersham ImageQuant western blot imaging system (Cytiva, Global Life Sciences Solutions, Wilmington, DE, USA) to capture autofluorescence associated with cell death under UV light. Cell death was scored at the same timepoint on a modified version of a previously described scale [18], modified from 0 (no necrosis observed) to 5 (confluent necrosis observed). Each construct was assayed in three independent experiments, each comprising nine infiltrated leaves (three leaves each on three plants).

HR scores were analysed using the bestHR R package [19] with 100 bootstrap resamples. Mean ranks for each test sample were compared against the bootstrap distribution of the paired empty vector control, using a lower cut-off of 0.025 and an upper cut-off of 0.975; samples falling outside of these cut-offs were considered significantly different from the control.

### Generation of transgenic *A. thaliana* lines

Transgenic *A. thaliana* (Col-0) lines were generated for each *H. schachtii* effector by *Agrobacterium-*mediated floral dip, using GV3101::pSOUP strains carrying effector, GFP and empty vector constructs. Donor plants were grown at 19 °C under 16 h light/8 h dark photoperiod, 250 µMol m^-2^ s^-1^ light intensity and 65 % humidity. Plants were dipped after bolting in *A. tumafaciens* suspension in dipping medium containing 5 % (w/v) sucrose and 0.05 % (w/v) MES, pH 5.6, with 0.05 % (v/v) Silwet L-77 for 1 minute. Wild-type Col-0, empty vector and GFP lines were generated/maintained as parallel controls.

T1 seed was collected in bulk, and transformants were identified by RFP fluorescence of the seed coat using a Leica M205 FA stereomicroscope with fluorescence (Leica Microsystems, Wetzlar, Germany). Approximately 10 independent T1 transformants, each representing a separate transformation event, were sown per construct. Seeds were surface sterilised using 20 % (v/v) household bleach and sown on KNOP medium containing 0.8% Daishin agar and Gamborg Vitamin B5 solution in 5 cm deep Petri dishes, and stratified in the dark at 4°C for 48 hours.

Plates were then transferred to a growth cabinet and grown at 21 °C, 16 h light/20 °C, 8 h dark for 34 days, at 60 μmol m^-2^ s^-1^ light intensity, arranged by shelf in a randomised design. Controls were grown alongside the effector lines. Each plate was imaged from above and below twice weekly between 6 and 34 days post-stratification, using a custom imaging platform previously described for imaging *A. thaliana* lines infected with cyst nematodes [21]. Individual plants were also visually inspected and manually scored for growth and developmental abnormalities, including absent or reduced germination, early seedling lethality, dysregulated growth, and mild and severe growth arrest (Table S6).

### Image preprocessing and segmentation

Shoot segmentation was performed on the above-ground images using pre-existing custom Python scripts to generate a binary shoot mask [23]. For root analysis, the petri dish region was first located from within the below-ground images using circular Hough transform detection [30] and subsequently cropped from the original image. The cropped images were then divided into overlapping 512 × 512-pixel patches using a sliding-window approach, and each patch was segmented independently using Root-TransUNet [22]. Patch-level predictions were then mapped back to their original spatial coordinates and combined to reconstruct a binary root mask for the complete cropped petri dish image.

### Growth parameter extraction

Shoot and root areas of individual T1 plants were quantified as the total number of foreground pixels in their respective binary segmentation masks. A QR-code present in each image was used as a spatial calibration reference. The physical width of the QR code was measured manually, while its corresponding width in pixels was determined using computer vision. The area was converted from pixel units to mm^2^ according to the following equation:

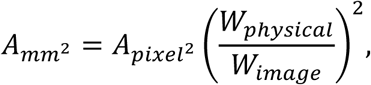

where *A_pixel²_* is the foreground area in pixel units, *W_p_*_ℎ*ysical*_ is the measured physical width of the QR code in millimetres, and *W_image_* is the corresponding QR code width in pixels.

Calibrated area measurements were linked to individual T1 plants and their respective imaging time points. Individual T1 replicates were excluded before analysis if their growth trajectories were incomplete. A replicate was excluded if it had fewer than three valid imaging timepoints, if it was imaged over less than four days, or if it had fewer than 80 % of the median number of timepoints of the other replicates in the same line. Replicates were also excluded if final area was exactly zero in both the shoot and the root. For the remaining replicates, measurements over the time-series were aggregated to produce per plant growth trajectories for each line, as well as a mean growth trajectory per line. Static and dynamic growth parameters were extracted from each growth trajectory according to the definitions provided in Table 1.

**Table 1.** Definitions and units of growth parameters extracted from shoot and root growth trajectories.

| **Parameter** | **Unit** | **Definition** |
|---|---|---|
| Final area | *mm*<sup>2</sup> | Area at the final imaging time point |
| Area under the growth curve (AUC) | *mm*<sup>2</sup> · *day* | Integral of the area trajectory over the observation period |
| Mean absolute growth rate (mean AGR) | *mm*<sup>2</sup> · *day*<sup>−1</sup> | Arithmetic mean of the interval-specific changes in area per unit time. |
| Maximum absolute growth rate (maximum AGR) | *mm*<sup>2</sup> · *day*<sup>−1</sup> | Maximum interval-specific AGR calculated from the growth trajectory |
| Mean relative growth rate<br>(mean RGR) | *day*<sup>−1</sup> | Arithmetic mean of the valid interval-specific changes in the natural logarithm of area per unit time |
| Maximum relative growth rate<br>(maximum RGR) | *day*<sup>−1</sup> | Maximum valid interval-specific RGR calculated from the growth trajectory |
| Final relative growth rate<br>(final RGR) | *day*<sup>−1</sup> | Relative growth rate during the final observation interval |
| Time to 10 mm<sup>2</sup> | day | Time at which the area first reached 10 mm<sup>2</sup> |

### Statistical tests on individual growth parameters

Relationships between growth parameters were assessed across the whole dataset, for the shoot and root, using Spearman’s rank correlation. Correlations were calculated across lines, including controls, using the mean value of each parameter across remaining replicates. Lines with fewer than three replicates were excluded from statistical analyses. For each line, the eight growth parameters for each remaining replicate were compared against those of pooled controls (wild-type Col-0, empty vector and GFP) using a two-sided Mann-Whitney U test. P-values were corrected for multiple testing across lines using the Benjamini-Hochberg method, separately for each parameter and tissue, and differences were considered significant at FDR < 0.05. Analyses were performed in R v4.2.1.

### Phenotypic clustering

For each tissue and parameter, the mean (µ) and population standard deviation (σ) were calculated across all remaining replicates, including controls. For time to 10 mm^2^, replicates that never reached 10 mm^2^ were assigned a capped value of 35 days post stratification and included in this calculation. Each line was summarised by the median value of each parameter across its replicates, ignoring missing values. The median (m) was converted to a Z-score (m - µ / σ). Finally, lines were clustered by Euclidean distance with Ward’s hierarchy, using the combined Z-scores for both shoot and root (16 parameters per line). The resulting tree was arbitrarily divided into 12 cluster based on biological interpretability and visualised using both a heatmap with associated dendrogram, and a UMAP projection (Fig. 4).

## Acknowledgements

We thank Jonathan Jones and Xiao Lin (The Sainsbury Laboratory, Norwich, UK) for kindly providing the PITG_12791 expression construct. Work on plant-parasitic nematodes at the University of Cambridge is supported by DEFRA licence 125034/359149/3, and funded by BBSRC grants BB/R011311/1, BB/S006397/1, BB/X006352/1, and BB/Y513246/1 a Leverhulme grant RPG-2023-001, and a UKRI Frontier Research Grant EP/X024008/1. A.D. receives funding from the BBSRC funded CTP Sustainable Agricultural Innovation, the Cambridge Trust (Cambridge Trust Scholarship) and Girton College Cambridge (Rosalie Crawford Girton Scholarship). BM receives funding from Trinity-Cawthorn PhD Studentship in Crop Science.

## Data availability

Raw images and segmentation masks will be available in Dryad (DOI: 10.5061/dryad.fbg79cpck).

## Scripts available at

Generation of shoot binary masks: https://github.com/OlafKranse/A_low_cost_imaging_tower

Generation of root binary masks and growth parameter extraction: https://github.com/JieZhou1025/Root-nematode-interaction

Phenotype clustering: https://github.com/chongjing/ProjectPotpourri/tree/main/10.Hschachtii_PhenotypeCluster

## Supplementary Figures

**Figure S1.**
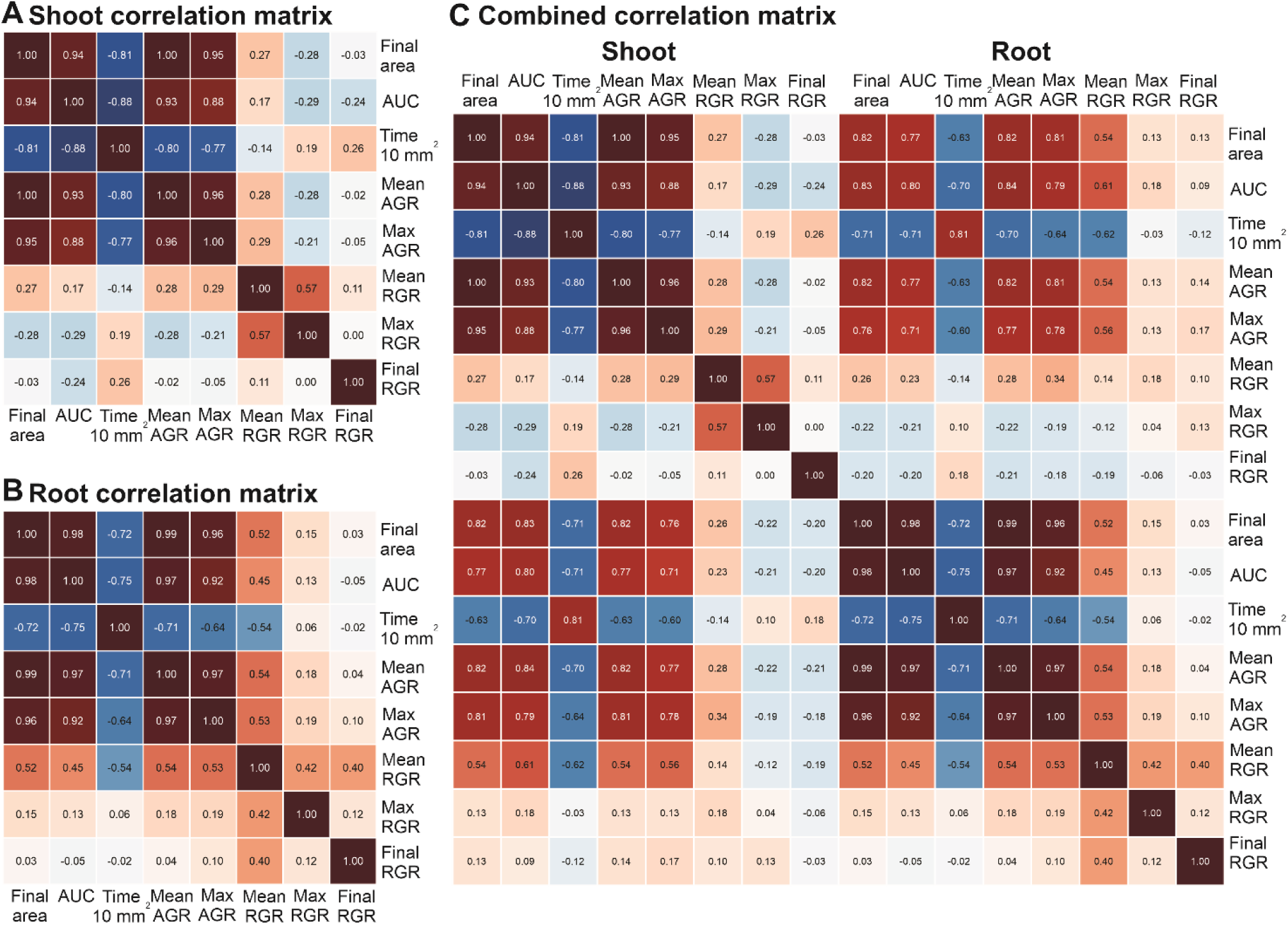
Correlation matrices between growth parameters for shoot and root tissues. Correlation matrices showing Spearman’s rank correlation coefficients between all eight growth parameters in the shoot (A), the root (B) and both tissues (C) across all effector overexpression lines and controls, where red denotes a positive correlation, blue a negative correlation, and colour intensity denotes strength of correlation between two parameters. ρ values are shown for each comparison.

## Notes

### Competing Interest Statement

The authors have declared no competing interest.

